# Magnitude, dynamics, and correlates of the humoral immune response to Shigella infection in Zambian children under 5 years of age

**DOI:** 10.64898/2026.12.08.772197

**Authors:** Sam Miti, Seter Siziya, Roma Chilengi, Michelo Simuyandi, Caroline Chisenga, Anya Bialik, Shiri Meron-Sudai, Sophy Goren, Valeria Asato, Imasiku Ilubala, Dani Cohen

## Abstract

**Background:** Shigella is a leading cause of moderate-to-severe diarrhea and related deaths among young children in low- and middle-income countries (LMICs). Yet longitudinal data describing antibody responses after naturally acquired infection in African children remain limited. To inform candidate vaccine evaluation in these settings, we characterized the magnitude, dynamics, functional activity, and correlates of humoral responses following Shigella infection in Zambian children under five years of age.

**Methods:** This immunological study was nested within hospital-based surveillance for diarrhoeal disease in Ndola, Zambia. Children with ipaH LAMP-defined shigellosis were followed from the acute phase to 4 and 12 weeks. Plasma IgG and IgA against S. flexneri 2a, S. flexneri 6, and S. sonnei LPS and IpaB were measured by ELISA. Longitudinal changes in log10-transformed titers were assessed using linear mixed-effects models. Prespecified demographic, clinical, microbiological, and inflammatory correlates were examined using time-by-correlate interactions. Serum bactericidal activity (SBA) was assessed in selected LPS-IgG responders.

**Results:** Among 186 children with LAMP-defined shigellosis, 82 contributed acute-phase antibody measurements; 55 and 45 had measurements at 4 and 12 weeks, respectively. IgG responses differed by antigen. Anti-SF6 IgG increased significantly at 4 and 12 weeks, while anti-IpaB IgG showed the largest rise and was significantly higher at 12 weeks. Four-fold responses at 12 weeks were heterogeneous and most frequent for IpaB. In contrast, systemic IgA responses were limited, with little evidence of sustained convalescent increases. The strongest correlates of IgG response were observed for IpaB: longitudinal trajectories differed by bacterial burden (time × CT p=0.010) and stool PTX3 (p=0.006). Functional responses were much less frequent than LPS-binding IgG responses (4/15; 16%).

**Conclusions:** Natural Shigella infection in young Zambian children elicited heterogeneous and generally modest systemic antibody responses. IgG responses were more evident than IgA responses, and stronger anti-IpaB responses were associated with greater bacterial burden and intestinal inflammation. These findings provide a natural-infection benchmark for evaluating immune responses elicited by candidate Shigella vaccines in young children in high-burden settings.

## Introduction

Shigella spp. is a common cause of severe diarrhoeal morbidity worldwide, with the greatest burden occurring among children under five years of age in low- and middle-income countries (LMICs) (1–4). Beyond acute diarrhoeal disease, repeated or persistent Shigella infections have been associated with impaired linear growth and other adverse developmental outcomes (5–7). The low infectious dose of Shigella facilitates transmission, while increasing antimicrobial resistance further complicates clinical management and strengthens the rationale for effective vaccination (8–10) when a licensed Shigella vaccine will be available.

Natural shigellosis induces predominantly serotype-specific immunity, with the O-specific polysaccharide component of lipopolysaccharide (LPS) representing a major target of the protective antibody response (11–13). This epidemiological and immunological evidence has supported development of O-antigen-based vaccines. An O-specific conjugate vaccine delivered parenterally against *Shigella sonnei* shigellosis demonstrated efficacy in field studies conducted in young adults and in older children in Israel (14–16). However, the vaccine efficacy and immunogenicity were much lower in the youngest children (16). A second generation of Shigella conjugate vaccines currently under clinical development aim to close this gap and be immunogenic in efficacious in infants and youngest children in LMICs where the burden of diseases is the greatest (17).Serum IgG against Shigella LPS has been associated with protection against homologous disease (18), but considerably less is known about the magnitude, kinetics, and functional quality of antibody responses after documented natural infection in young children living in high-transmission African settings. Such populations may differ from adults and children in lower-transmission settings because of age-dependent immune maturation, repeated prior exposure, high baseline antibody levels, nutritional and environmental factors, and differences in the intensity and inflammatory characteristics of infection. Information on systemic IgA responses and on responses to conserved protein antigens such as IpaB is also limited.

A hospital-based surveillance study of diarrhoeal disease and shigellosis in Ndola, Zambia, provided an opportunity to characterize humoral immunity following naturally acquired infection in children under five years of age. We examined acute and convalescent IgG and IgA responses to LPS from S. flexneri 2a, S. flexneri 6, and S. sonnei and to IpaB; assessed the concordance between LPS-specific IgG rises and serum bactericidal activity; and evaluated demographic, clinical, microbiological, and inflammatory correlates of longitudinal IgG responses. These data provide a natural-infection benchmark against which immune responses elicited by candidate Shigella vaccines can be interpreted in the population in which vaccination is most needed.

## Methods

### Study design and participant selection

This immunological study was nested within hospital-based surveillance for shigellosis conducted at Arthur Davison Children’s Hospital (ADCH), Ndola, Zambia, between May 1, 2020, and November 30, 2021. A case of shigellosis was operationally defined as a child admitted with diarrhoea (≥2 watery stools per day) whose stool sample tested positive for the ipaH gene by loop-mediated isothermal amplification (LAMP). Children meeting this definition were eligible for extended serological follow-up. Because enteroinvasive Escherichia coli (EIEC) also carries ipaH, the case definition was based on evidence that EIEC is substantially less common than Shigella in comparable settings and that ipaH-positive molecular profiles closely resemble culture-confirmed Shigella infections (19–21). Children with known chronic gastrointestinal conditions were excluded.

After written parental or guardian consent, plasma was collected during acute illness and at approximately 4 weeks (±1 week) and 12 weeks (±2 weeks) after infection.

#### Sample collection and processing

Acute blood samples were obtained from residual clinical specimens whenever possible to minimize additional venipuncture. Follow-up samples were obtained by dedicated venipuncture. Blood was collected in EDTA tubes, centrifuged, and plasma aliquots were stored at −80°C until testing. Stool samples collected at admission were processed for molecular testing and for measurement of inflammatory markers.

### Laboratory assays

#### LAMP detection of Shigella

The primary diagnostic assay targeted ipaH and was performed according to a previously validated field-adapted protocol (22).

#### Quantitative PCR

A random subset of stool specimens from children included in serological follow-up was additionally tested for ipaH by quantitative PCR (qPCR). Genomic DNA was extracted using the STARMag Universal Cartridge kit (Seegene, Düsseldorf, Germany) on the Hamilton Microlab Starlet platform and analyzed with the Seegene Allplex GI-EB assay on a CFX96 instrument (Bio-Rad, Marnes-la-Coquette, France). Results were interpreted using Seegene Viewer software. Lower cycle-threshold (CT) values were considered indicative of higher bacterial burden.

#### Antibody measurement

Plasma IgG and IgA antibodies were measured by in-house ELISA at Tel Aviv University as previously described (23). Purified LPS from S. flexneri 2a, S. flexneri 6, and S. sonnei and recombinant IpaB were used as coating antigens (24). Samples were tested in eight serial two-fold dilutions, beginning at 1:100 for IgG and 1:25 for IgA, with a control sample included on each plate. Samples from the same child were tested on the same plate to minimize inter-assay variability. Endpoint titer was defined as the highest plasma dilution yielding an optical density ≥0.2. For IgA, samples with OD <0.2 at the starting 1:25 dilution were considered below the assay detection limit and assigned a titre of 12.5 (half the lowest dilution tested) for statistical analyses and calculation of GMTs. A ≥4-fold rise relative to baseline was considered a serological response.

#### Serum bactericidal activity

SBA was measured as previously described (23), using baby-rabbit complement and S. flexneri 2a strain 2457T, S. flexneri 6 Sc544 and S. sonnei 6831 as target strains. Bactericidal activity was defined as a ≥50% reduction in colony counts relative to the control, and the highest serum dilution meeting this criterion was recorded as the endpoint titer. A ≥4-fold rise in SBA titer relative to baseline defined a functional response.

#### Inflammatory biomarkers

PTX3, a marker of innate immune activation and tissue inflammation, was measured in acute plasma and stool supernatant using a commercial quantitative ELISA PTX3 according to the manufacturer’s instructions (DuoSet, DY1826, R&D systems, Minneapolis, MN, USA)(24).

### Statistical analysis

Antibody titers were log10-transformed before analysis because of their right-skewed distribution. Antibody levels during acute illness (baseline) and at 4 and 12 weeks were summarized as geometric mean titers (GMTs) with 95% confidence intervals (CIs), obtained by back-transformation of means and corresponding CIs on the log10 scale. Descriptive GMTs were calculated using all available measurements at each time point. Geometric mean titer ratios (GMTRs) at 4 and 12 weeks were calculated relative to the acute-phase GMT. The proportions of children with ≥4-fold rises were calculated among children with paired baseline and corresponding follow-up measurements.

Longitudinal changes in IgG and IgA titers were evaluated using linear mixed-effects models (LMMs), with log10-transformed antibody titer as the dependent variable, time (baseline, 4 weeks, and 12 weeks) as a categorical fixed effect, and participant as a random effect to account for within-child correlation. Analyses were restricted to children with a baseline antibody measurement and at least one follow-up measurement at 4 or 12 weeks. Thus, children with baseline plus 4-week, baseline plus 12-week, or all three measurements contributed to the models; children with baseline only and those with follow-up measurements but no baseline were excluded.

Model-based comparisons of 4- and 12-week titers with baseline were performed for each antigen. P values for these pairwise comparisons were adjusted using the Benjamini–Hochberg (BH) procedure, with IgG and IgA treated as separate families of analyses. A sensitivity analysis restricted to the 30 children with complete measurements at baseline, 4 weeks, and 12 weeks assessed the consistency of IgG findings in a balanced subset.

Pre-specified demographic, clinical, microbiological, and inflammatory correlates of longitudinal IgG responses were examined separately for each antigen using LMMs containing time, the correlate, and a time-by-correlate interaction as fixed effects, with participant as a random effect. Correlates were age, sex, interval from illness onset to acute sampling, antibiotic treatment at admission, number of diarrhoeal stools per day, axillary temperature, history of fever, bacterial burden defined by ipaH qPCR CT, plasma PTX3, and stool PTX3. The time-by-correlate interaction was the pre-specified test of whether longitudinal trajectories differed between strata. Within each correlate analysis, comparisons of 4- and 12-week titers with baseline were BH-adjusted. Because interaction terms represented pre-specified tests of effect modification within the defined analytical framework, their model-derived p values were reported without additional multiplicity adjustment.

For presentation of correlate analyses, observed stratum-specific GMTs and 95% CIs were calculated descriptively using all available measurements at each time point; therefore, the descriptive sample sizes in Supplementary Tables S2–S5 may differ from those contributing to the longitudinal models. Model-derived p values were based exclusively on the restricted longitudinal population defined above.

Concordance between binding and functional responses by means of SBA was assessed as the proportion of children with a ≥4-fold LPS-specific IgG rise who also had a ≥4-fold SBA rise against the corresponding serotype. Children without a baseline SBA measurement were not evaluable for fold-rise analyses, and missing follow-up measurements were not imputed. All tests were two-sided and p<0.05 was considered statistically significant. Analyses were performed using IBM SPSS Statistics [version 31; IBM Corp., Armonk, NY, USA] and WinPepi Version 11.65.

### Ethical considerations

The immunological substudy was approved by the Tropical Diseases Research Centre ethics committee. Written informed consent for use of blood samples and follow-up blood draws was obtained from parents or guardians.

## Results

### Study population

Between May 2020 and November 2021, 1,685 children under five years of age admitted to ADCH with diarrhoea were enrolled in the surveillance study. Stool specimens from 950 children were tested by ipaH LAMP, identifying 186 (19.6%) cases of shigellosis. Eighty-two children contributed acute-phase IgG measurements, with 55 and 45 contributing measurements at 4 and 12 weeks, respectively. Children included in the antibody study were similar demographically to the overall shigellosis case group (Table 1); the median age was 20 months and approximately half were male.

### Magnitude and dynamics of IgG responses

IgG responses varied by antigen and time after infection (Table 2; Figure 1). GMTs increased between acute illness and 12 weeks for all four antigens. In longitudinal LMM analyses, anti-SF6 IgG increased significantly at both 4 and 12 weeks (BH-adjusted p=0.004 and p=0.017, respectively).

**Fig. 1:**
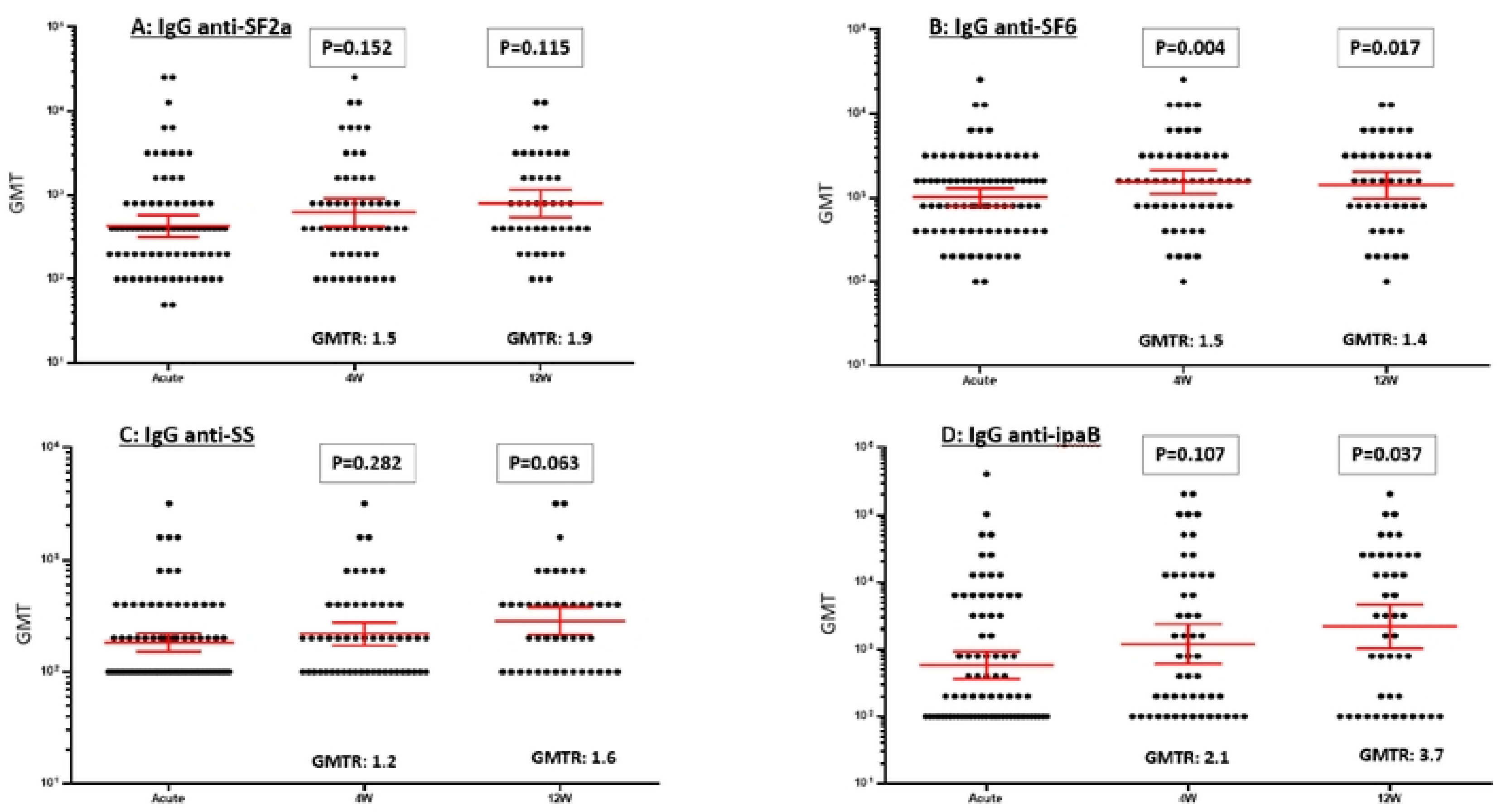
IgG antibody responses to Shigella LPS and IpaB antigens during acute infection and convalescence in Zambian children under 5 years of age. IgG antibody titers against (A) *S. flexneri* 2a LPS, (B) *S. flexneri* 6 LPS, (C) *S. sonnei* LPS, and (D) IpaB are shown during acute infection and at 4 and 12 weeks of follow-up. Individual points represent antibody titers from all available samples at each time point; red horizontal lines and error bars indicate the geometric mean titer (GMT) and 95% confidence interval. Geometric mean titer ratios (GMTRs) at 4 and 12 weeks are calculated relative to the acute-phase GMT. P values for comparisons with acute stage were derived from linear mixed-effects models restricted to children with an acute-phase measurement and at least one follow-up measurement and were adjusted for multiple comparisons using the Benjamini-Hochberg procedure. Antibody titers are displayed on a logarithmic scale. SF2a, *Shigella flexneri* 2a; SF6, *Shigella flexneri* 6; SS, *Shigella sonnei;* IpaB, invasion plasmid antigen B; GMT, geometric mean titer; GMTR, geometric mean titer ratio.

SF2a and S. sonnei IgG increased more gradually, but their pairwise changes were not statistically significant after adjustment. Anti-IpaB showed the largest increase, from a GMT of 583 during acute illness to 1,206 at 4 weeks and 2,177 at 12 weeks; the 12-week increase was significant (BH-adjusted p=0.037). Corresponding GMTRs are shown in Figure 1.

Individual responses were heterogeneous. At 12 weeks, ≥4-fold rises were observed in 29.7% of children for SF2a, 10.8% for SF6, 8.1% for S. sonnei, and 35.1% for IpaB (Table 2).

The breadth of the LPS-specific IgG response increased during convalescence. At 4 weeks, none of 46 children demonstrated a ≥4-fold increase to more than one LPS antigen, whereas responses to multiple LPS antigens emerged by 12 weeks, including 5 children with ≥4-fold increases to two LPS antigens and one child to all three LPS antigens.

In a sensitivity analysis restricted to 30 children with complete samples at all three time points, GMT trajectories were broadly consistent with the primary analysis (Supplementary Table S1), while individual trajectories demonstrated substantial heterogeneity in response magnitude and timing (Figure 2).

**Figure 2:**
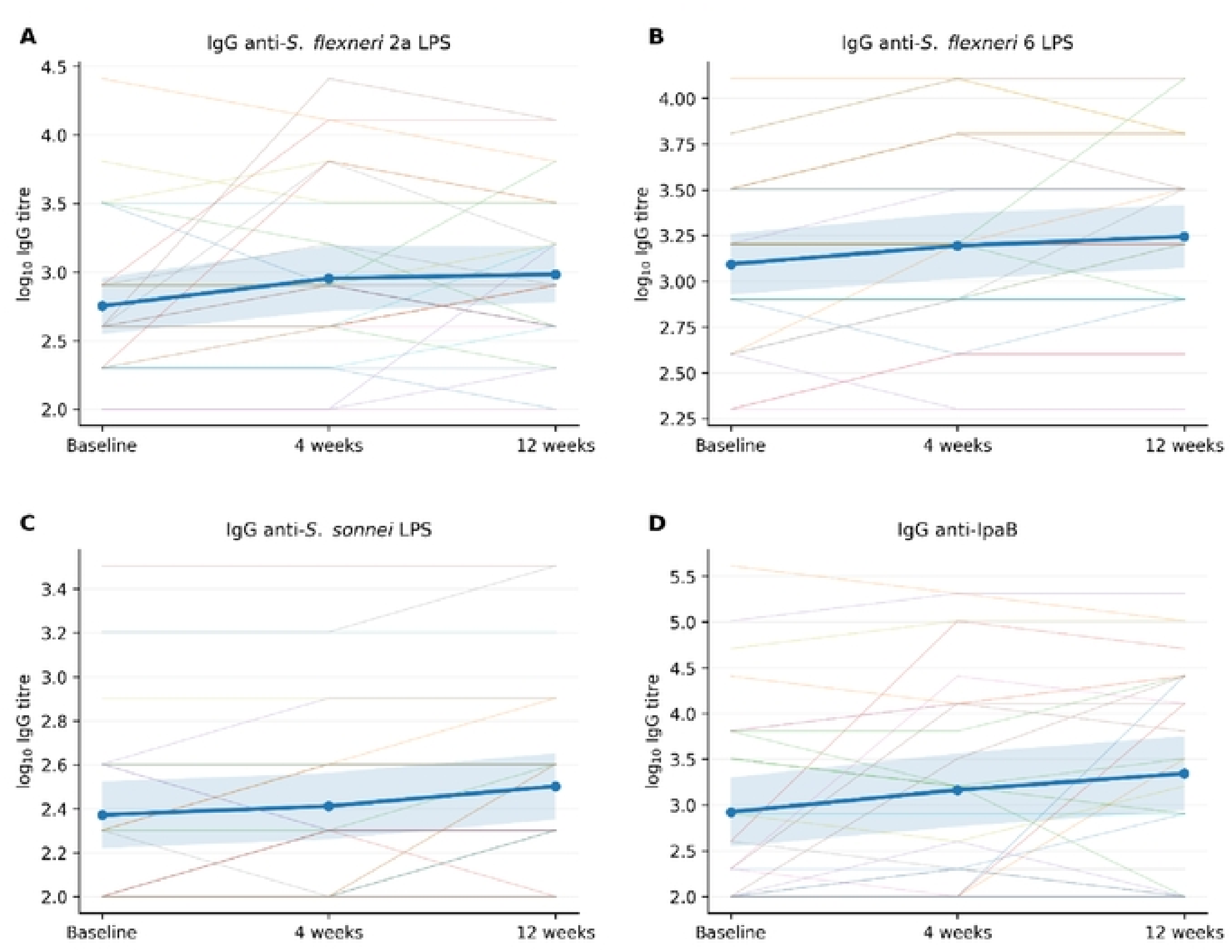
Individual child-level trajectories together with the geometric mean trajectory and 95% CI for children with three consecutive plasma samples. Individual trajectories of IgG antibodies against (A) *S. flexneri* 2a LPS, (B) *S. flexneri* 6 LPS, (C) *S. sonnei* LPS, and (D) IpaB are shown for 30 children with plasma samples available at baseline, 4 weeks, and 12 weeks. Thin lines represent individual children; the bold line and shaded area represent the geometric mean trajectory and its 95% confidence interval, respectively. Antibody titers are displayed on a log10 scale.

### Magnitude and dynamics of IgA responses

In contrast to IgG, circulating IgA responses were limited (Table 3). GMTs showed little evidence of a sustained convalescent increase, and ≥4-fold rises were uncommon. Anti-SF2a IgA remained broadly unchanged, while anti-IpaB IgA showed only a small, non-significant increase. Anti-SF6 IgA GMTs decreased from 48.2 at baseline to 35.4 at 4 weeks and 33.0 at 12 weeks (BH-adjusted p=0.021 and p=0.016, respectively). Anti-S. sonnei IgA decreased from 37.5 to 26.7 at 4 weeks (p=0.003) and remained modestly below baseline at 12 weeks (p=0.045). Despite statistical significance, the magnitude of these decreases was small and was accompanied by very low frequencies of ≥4-fold rises, indicating an overall absence of a substantial systemic IgA response during convalescence.

At 12 weeks, ≥4-fold IgA rises were observed in 13.5% of children for SF2a and in only 2.7–5.4% for the other antigens. Individual trajectories among the 30 children with complete samples further illustrated predominantly low and stable IgA titers, particularly against IpaB, with occasional transient increases or decreases in LPS-specific IgA (Supplementary Figure S1).

### Correlates of longitudinal IgG responses

Demographic, clinical, microbiological, and inflammatory correlates of longitudinal IgG responses were examined using LMMs (Table 4, Supplementary Tables S2–S5). Differential responses between strata were assessed by the pre-specified time-by-correlate interaction, while within-stratum comparisons with baseline were BH-adjusted.

The strongest correlate associations were observed for IpaB. Longitudinal responses differed by bacterial burden (time × CT p=0.010) and stool PTX3 (p=0.006). Among children with CT<30, the observed anti-IpaB GMT increased from 318 at baseline to 5,298 at 12 weeks (BH-adjusted p<0.001), whereas corresponding longitudinal comparisons among children with CT≥30 were not significant. Among children with stool PTX3 ≥1, the observed GMT increased from 354 to 7,611 (BH-adjusted p<0.001), while no significant longitudinal change was observed among children with stool PTX3 <1.

For SF2a LPS, significant time-by-correlate interactions were observed for sex (p=0.046) and stool PTX3 (p=0.047). Several additional within-stratum changes were observed, including increases among children with ≥5 diarrhoeal stools/day and those with higher bacterial burden (CT<30), although the corresponding interaction tests were not significant. For SF6 LPS, no interaction reached statistical significance; the strongest differential pattern was observed for bacterial burden (p=0.058), with a significant 4-week increase among children with CT<30 (BH-adjusted p=0.002) but not among those with CT≥30. For S. sonnei LPS, stool PTX3 showed a significant interaction (p=0.039).

### Relationship between LPS-specific IgG and serum bactericidal activity

Functional antibody responses by means of bactericidal activity were less frequent than LPS-specific IgG responses (Table 5). Among children classified as having a ≥4-fold LPS-specific IgG rise, a corresponding ≥4-fold SBA rise was demonstrated in 4/25 (16.0%) children [3/13 (23.0%) for S. flexneri 2a, 0/6 for S. flexneri 6, and 1/6 (16.6%) for S. sonnei. Thus, only a minority of marked LPS-binding IgG responses were accompanied by detectable increases in bactericidal activity.

## Discussion

In this longitudinal study of young Zambian children with molecularly defined shigellosis, natural infection elicited heterogeneous systemic antibody responses that differed markedly by antigen and immunoglobulin class. IgG responses were generally modest with the clearest population-level increase against SF6 LPS and the largest fold increase against IpaB. In contrast, systemic IgA showed little evidence of a sustained convalescent response. The magnitude and trajectory of IgG responses also varied according to characteristics of the acute infection, with the strongest associations observed between anti-IpaB responses and both bacterial burden and stool PTX3. Finally, substantial rises in LPS-binding IgG were only infrequently accompanied by corresponding increases in bactericidal activity.

### Magnitude and kinetics of the IgG response

The generally modest and heterogeneous IgG responses should be interpreted in the context of substantial previous *Shigella* exposure in children living in endemic settings. Serum IgG to *Shigella* LPS is acquired with age and exposure and has been associated with serotype-specific protection against shigellosis(25,26). Recent African studies in healthy young children demonstrate progressive acquisition of antibodies to multiple *Shigella* antigens during early childhood(27–29). Thus, the acute-phase measurement in the present study should not necessarily be regarded as an immunologically naïve baseline. Pre-existing antibody from previous symptomatic or asymptomatic infection may dampen the apparent fold-rise following a new infection and contribute to the marked inter-individual heterogeneity observed.

Despite this background immunity, IgG GMTs increased during convalescence for all four antigens, although with different kinetics. The response to SF6 was evident relatively early, while SF2a and *S. sonnei* responses evolved more gradually and IpaB showed the largest increase by 12 weeks. These findings support IpaB as a broad marker of cumulative *Shigella* exposure, ipaB being common to all Shigella serotypes whereas LPS responses characterize serotype- or serogroup-specific immune experience as has been also shown in Israeli children(26).

The strong association of the ipaB response with bacterial burden and stool PTX3 further suggests that exposure to bacterial antigen and the intensity of intestinal inflammation may influence the subsequent systemic response to IpaB. These observations do not establish causality, but they identify biologically plausible determinants of response magnitude that warrant confirmation in larger cohorts.

The emergence of responses to multiple LPS antigens at 12 weeks, which was not observed at 4 weeks, suggests that the detectable humoral response may broaden during convalescence.

Whether this reflects continued maturation of the response to the index infection, previous or intercurrent exposures in this highly endemic setting, or other mechanisms cannot be determined from the present data.

### Limited systemic IgA response

Systemic IgA responses contrasted markedly with IgG. There was little evidence of a sustained convalescent increase, and ≥4-fold responses were uncommon. Although modest decreases in SF6- and *S. sonnei*-specific IgA reached statistical significance at selected time points, their small magnitude and low responder frequencies argue against substantial biological significance.

The limited IgA response may partly reflect immunological maturation in young children. Serum IgA is physiologically low during infancy and increases gradually with age(30).

Recent studies from endemic African settings demonstrate progressive acquisition of *Shigella*-specific IgA during early childhood(27). Moreover, serum IgA should not be considered a surrogate for intestinal secretory IgA. Thus, the weak circulating response observed here does not exclude a mucosal IgA response to infection.

### Correlates of longitudinal IgG response

The correlate analyses further illustrate the heterogeneity of natural immunity. For LPS-specific IgG, significant interactions were observed for sex and stool PTX3 with SF2a and for stool PTX3 with S. sonnei, while the SF6 interaction with bacterial burden approached the conventional significance threshold. These associations were less consistent than those observed for IpaB. Several significant longitudinal changes also occurred within individual strata despite non-significant interaction terms. Such findings are potentially informative but should not be interpreted as evidence that trajectories differ between strata, because the interaction is the appropriate formal test of effect modification. Small subgroup sizes reduced precision and may have limited power to detect differential trajectories.

### Binding and functional antibody responses

The SBA findings add a functional dimension to the binding-antibody results. Only a minority of children with large LPS-specific IgG rises showed a parallel ≥4-fold increase in bactericidal activity. This distinction is important because serum anti-LPS IgG is supported as a correlate of protection against homologous shigellosis, with both observational and vaccine studies demonstrating relationships between antibody level and protection (25,31). Protective threshold analyses have further shown that defined anti-*S. sonnei* LPS IgG concentrations can predict vaccine efficacy and correlate with SBA(18). The limited concordance observed here suggests that antibody quantity and functional quality induced by Shigella natural infection should nevertheless be considered complementary rather than interchangeable measures, particularly in young children and this may change in older ages with the maturation of the immune system. In line with our findings, a previous study conducted in Bangladesh demonstrated delayed and reduced adaptive responses to *Shigella* antigens in children compared with adults (32) and very recent one in Bangladesh as well shows significantly lower humoral anti-Shigella LPS and ipaB in younger compared with older children (33).

#### Informing Shigella vaccine development

These findings provide a natural-infection benchmark for interpreting vaccine-induced immunity. A vaccine for young children in high-burden settings may need not merely to reproduce the response induced by infection, but to elicit a more consistent, durable, and functionally active response. This is particularly relevant because protection associated with O-antigen conjugate vaccines has been age dependent (15,16) while higher serum anti-LPS IgG concentrations are associated with greater protection (25)

Recent advances in conjugate and other O-antigen-based Shigella vaccines aim to induce strong binding and functional responses in young children and infants(14). In a very recently published phase 2a study in Kenyan infants, the synthetic glycan-based *S. flexneri* 2a conjugate vaccine SF2a-TT15 induced high anti-SF2a LPS IgG and SBA functional responses providing the proof of principle that vaccination with a potent conjugate vaccine can induce binding and functional anti-LPS responses substantially exceeding those typically acquired naturally in infants in endemic settings(34). Such findings support the feasibility of establishing robust immunity through vaccination before or during the period of greatest natural exposure.

#### Strengths and limitations

Major strengths of this study include its longitudinal design in a high-burden African Sub-Saharan paediatric population, molecular identification of shigellosis, assessment of both IgG and IgA against multiple LPS antigens and IpaB, evaluation of pre-specified clinical and biological correlates using repeated-measures models, and inclusion of a functional SBA assessment. The use of LMMs allowed children with a baseline and at least one follow-up measurement to contribute to longitudinal inference while accounting for within-child correlation, and the complete-triad analysis provided a complementary balanced assessment.

Several limitations should be considered. Follow-up attrition reduced the number of samples available at 12 weeks and limited power in some correlate strata. The infecting Shigella species and serotype were not available for all children; consequently, LPS-specific responses could not be classified consistently as homologous or heterologous to the infecting strain. The ipaH-based case definition may theoretically include EIEC, although available epidemiological and molecular evidence supports Shigella as the predominant source of ipaH positivity in this setting. Intercurrent Shigella or other enteric infections during follow-up could have influenced convalescent titers.

Acute samples were obtained after symptom onset rather than before infection and therefore cannot be considered true pre-infection measurements. Systemic antibody measurements do not directly measure mucosal immunity. Finally, SBA testing was limited to a selected and relatively small subset, and the correlate analyses included small strata; these findings therefore require confirmation in larger studies.

## Conclusions

Natural Shigella infection in young Zambian children induced heterogeneous and generally modest systemic humoral responses. IgG responses were more evident than IgA responses, with the largest increase observed for IpaB, whereas sustained systemic IgA responses were largely absent. Greater bacterial burden and higher stool PTX3 were associated with stronger longitudinal anti-IpaB responses, suggesting that the intensity and inflammatory context of acute infection may influence subsequent humoral immunity. Increases in LPS-binding IgG were only infrequently accompanied by parallel increases in bactericidal activity. Together, these findings provide a natural-infection benchmark for the evaluation of candidate Shigella vaccines and support the importance of assessing not only antibody magnitude but also response consistency, kinetics, and functional activity in young children in high-burden settings.

## Notes

### Competing Interest Statement

The authors have declared no competing interest.

